# Metabolic fate of pre-emergence herbicides in annual ryegrass (*Lolium rigidum*) seedlings

**DOI:** 10.64898/2026.11.29.770062

**Authors:** Danica E Goggin, Gregory R Cawthray

## Abstract

As resistance to commonly-used herbicides increases in agricultural weeds, growers are relying more heavily on pre-emergence herbicides applied alone or in mixtures. Investigation of the basis for evolved resistance to pre-emergence herbicides and for potential synergism and antagonism between herbicides depends upon the ability to measure the metabolic transformations of these herbicides in crops and weeds. Currently, there is little information on the metabolic fate of the common pre-emergence herbicides trifluralin and prosulfocarb in plants, or on potential differences in the ability of susceptible and resistant weed populations to metabolise pyroxasulfone. In this study, liquid chromatography with high-resolution mass spectrometry was used to characterise the metabolites of trifluralin, prosulfocarb and pyroxasulfone in seedlings of annual ryegrass (*Lolium rigidum* Gaud.), in order to provide a baseline for future studies on resistance mechanisms and herbicide interactions. The metabolism of bixlozone was also further investigated.

## Introduction

Annual ryegrass (*Lolium rigidum* Gaud.) is the major weed of southern Australian cropping systems and is under intensive selection pressure from post-emergence herbicides such as glyphosate and the inhibitors of acetyl-CoA carboxylase and acetolactate synthase (Busi *et al*. 2021; Broster *et al*. 2022). In response to high levels of resistance to these herbicides, and as part of the minimum-tillage cropping system adopted by most growers over the past 30 years, reliance on pre-emergence herbicides to control annual ryegrass is increasing (Llewellyn *et al*. 2012; Broster *et al*. 2022). This has inevitably led to increasing frequencies of resistance to commonly-used pre-emergence herbicides such as trifluralin (inhibitor of microtubule assembly), prosulfocarb and pyroxasulfone (both inhibitors of very-long-chain fatty acid elongases, or VLCFAEs) (Busi *et al*. 2021; Broster *et al*. 2022), and the emergence of populations with resistance to the newer herbicide, bixlozone (inhibitor of deoxy-D-xylulose phosphate synthase) (Brunton *et al*. 2021).

The mechanisms of resistance to trifluralin are well-studied and can be due to alterations in the amino acid sequence of the target proteins, the α- and β-tubulins, and/or to enhanced metabolic detoxification of the herbicide (Chen *et al*. 2021). However, the identity of the trifluralin metabolites produced by annual ryegrass is unknown. Early studies on peanut and sweet potato identified dealkylation and/or reduction as the major pathways of trifluralin biotransformation, but most of these products remained phytotoxic (Biswas and Hamilton 1969). A later study on the role of cytochrome P450 monoxygenases (P450s) in resistance to dinitroaniline herbicides such as trifluralin identified an oxidation product of trifluralin, with a hydroxyl moiety being attached to one of the propyl arms of the molecule (Abdollahi *et al*. 2021).

The thiocarbamate group of VLCFAE inhibitors, of which prosulfocarb is a member, requires oxidation to the sulphoxide form in order to become herbicidally active (Tanetani *et al*. 2013a), but, to our knowledge, no papers identifying prosulfocarb metabolites in plants have been published. A 2007 scientific report by the European Food Safety Authority identified biotransformation products in barley which were named as “metabolites 2B, 2C, 2D and 2G”, all glucose conjugates, derived from cleavage of part or all of the thiocarbamate group (2B, 2C, 2D) or hydroxylation of the aromatic ring (2G) (EFSA 2007). The structure of metabolite 2B, with its oxidised S atom (EFSA 2007), suggests that it could be a metabolite of prosulfocarb sulphoxide rather than of parent prosulfocarb. An early study on metabolism of another thiocarbamate herbicide, *S*-ethyl-*N,N*-dipropylthiocarbamate (EPTC), in corn, demonstrated that the phytotoxic sulphoxide was further oxidised to the sulphone (also phytotoxic), which was then conjugated to reduced glutathione (GSH) (Horváth and Pulay 1980).

Metabolism of pyroxasulfone has been more thoroughly studied in plants. In 3- to 4-leaf wheat and annual ryegrass seedlings, this herbicide was predominantly conjugated to GSH via the sulphone group (the full GSH conjugate was named metabolite M15), although further metabolism in which glycine and glutamate were cleaved from the GSH moiety (metabolite M26) and the cysteine moiety was subsequently deaminated (metabolite M29) and then conjugated to glucose (metabolite M29-glc) means that metabolite M15 itself was not detected (Tanetani *et al*. 2013b). Later studies in tomato seedlings (Zhang *et al*. 2023) and wheat grains and straw (Lan *et al*. 2025) also identified: the cleaved pyrazole ring of pyroxasulfone (metabolite M1) and its desulphated (metabolite M3) or demethylated (metabolite M25) derivatives; a malonyl conjugate of M26 (metabolite M28) (Lan *et al*. 2025); the cysteine and malonyl-cysteine conjugates of metabolite M1; the glucoside of the cleaved isoxazolinone ring; and hydroxylation on the methyl group of the isoxazolinone ring of intact pyroxasulfone (Zhang *et al*. 2023). The study on tomato also reported a serine conjugate of pyroxasulfone as the major metabolite (Zhang *et al*. 2023), but its structure and molecular mass were identical to that of metabolite M26, derived from GSH conjugation (Tanetani *et al*. 2013b).

Bixlozone metabolism in annual ryegrass (Goggin *et al*. 2025) was shown to follow the same pattern as metabolism of clomazone, its sister herbicide, in late watergrass (*Echinochloa phyllopogon*) (Yasuor *et al*. 2010) and bearded sprangletop (*Leptochloa fusca* ssp. *fasicularis*) (Driver *et al*. 2020). Both bixlozone and clomazone, like prosulfocarb, are proherbicides which require activation by the plant, but in this case, it is a two-step oxidation to the phytotoxic 5-keto form (ElNaggar *et al*. 1992). Susceptible populations of the above grass weeds showed an accumulation of 5-keto bixlozone or 5-keto clomazone, whereas resistant populations preferentially hydroxylated the methyl group of the isoxazolinone ring and/or the aromatic ring, or performed only the first oxidation step at position 5 on the isoxazolinone ring, leading to the production of single and double-hydroxylated derivatives which can be further conjugated to sugars (Yasuor *et al*. 2010; Goggin *et al*. 2025).

Given that very little is known about the metabolism of trifluralin and prosulfocarb in annual ryegrass, and the metabolic profile of pyroxasulfone in susceptible vs. resistant populations has not yet been compared, this study aimed to catalogue the metabolites of trifluralin, prosulfocarb and pyroxasulfone in annual ryegrass, and to further investigate the conjugation of hydroxylated bixlozone, as a basis for future studies on the differential metabolism of pre-emergence herbicides in susceptible and resistant populations, and the effect of one herbicide on the metabolism of another when they are applied as a mixture.

## Materials and methods

### Generation of expected-metabolites list

The molecular formulae of the metabolites of trifluralin, prosulfocarb, pyroxasulfone and bixlozone were taken or deduced from the scientific literature and from regulatory documents relating to herbicide registrations, so that they could be used to generate extracted ion chromatograms from HR-LCMS analysis of annual ryegrass extracts. Potential trifluralin metabolites were the dealkylated and reduced derivatives identified in plants by Biswas and Hamilton (1969), the oxidised forms identified in *in vitro* P450 assays by Abdollahi *et al*. (2021) (alkyl-hydroxylated) and in soil by Lerch *et al*. (2003) (aryl-hydroxylated), along with potential conjugates with sugars and GSH (Table 1). The potential prosulfocarb metabolites were those listed in the EFSA (2007) document (metabolites 2B, 2C, 2D and 2G); the deduced structure of a putative glutathione conjugate based on the EPTC-GSH conjugate identified by Horváth and Pulay (1980); potential derivatives of this, based on the transformations undergone by glutathionylated pyroxasulfone (Tanetani *et al*. 2013b); and alkyl- and aryl-hydroxylated and sugar-conjugated derivatives (Table 1). The pyroxasulfone (Tanetani *et al*. 2013b; Zhang *et al*. 2023; Lan *et al*. 2025) and bixlozone (Goggin *et al*. 2025) metabolites identified in previous studies were used as the basis for metabolite searching in the current study (Table 1). Other potential unknown transformations of the four herbicides under study were investigated *in silico* using BioTransformer 3.0 (Wishart *et al*. 2022) and the Generate Expected Compounds node in Compound Discoverer v 3.5.1.172 (Thermo Fisher Scientific, Waltham, MA, USA), but this did not yield any plausible new molecules.

**Table 1.** List of potential herbicide metabolites used for generating extracted ion chromatograms. Putative glutathione-based metabolites of prosulfocarb were given the same numerical designation as their pyroxasulfone counterparts.

| **Parent herbicide** | **Potential metabolite** | **Chemical formula** | **Molecular mass (Da)** | **Reference<sup>a</sup>** |
|---|---|---|---|---|
| Trifluralin | Trifluralin | C<sub>13</sub>H<sub>16</sub>O<sub>4</sub>N<sub>3</sub>F<sub>3</sub> | 335.2796 | - |
|  | Single dealkylated trifluralin | C<sub>10</sub>H<sub>10</sub>O<sub>4</sub>N<sub>3</sub>F<sub>3</sub> | 293.1997 | 1 |
|  | Single reduced trifluralin | C<sub>13</sub>H<sub>18</sub>O<sub>2</sub>N<sub>3</sub>F<sub>3</sub> | 305.2966 | 1 |
|  | Single dealkylated + single reduced | C<sub>10</sub>H<sub>12</sub>O<sub>2</sub>N<sub>3</sub>F<sub>3</sub> | 263.2168 | 1 |
|  | Double reduced trifluralin | C<sub>13</sub>H<sub>20</sub>N<sub>3</sub>F<sub>3</sub> | 275.3137 | 1 |
|  | Double dealkylated + single reduced | C<sub>7</sub>H<sub>6</sub>O<sub>2</sub>N<sub>3</sub>F<sub>3</sub> | 221.1369 | 1 |
|  | Hydroxylated trifluralin | C<sub>13</sub>H<sub>16</sub>O<sub>5</sub>N<sub>3</sub>F<sub>3</sub> | 351.2790 | 2, 3 |
|  | Phenol derivative (TR-20) | C<sub>7</sub>H<sub>3</sub>O<sub>5</sub>N<sub>2</sub>F<sub>3</sub> | 252.1046 | 3 |
|  | Trifluralin-OH glucoside | C<sub>19</sub>H<sub>26</sub>O<sub>10</sub>N<sub>3</sub>F<sub>3</sub> | 513.4198 | - |
|  | Trifluralin GSH conjugate | C<sub>23</sub>H<sub>33</sub>O<sub>10</sub>N<sub>6</sub>F<sub>3</sub>S | 642.6045 | - |
|  | Hydroxylation products of Biswas & Hamilton (1969) metabolites | Add O to formula | Add 16 to mol mass | - |
| Prosulfocarb | Prosulfocarb | C<sub>14</sub>H<sub>21</sub>ONS | 251.3893 | - |
|  | Prosulfocarb sulphoxide | C<sub>14</sub>H<sub>21</sub>O<sub>2</sub>NS | 267.3887 | 4 |
|  | Prosulfocarb sulphone | C<sub>14</sub>H<sub>21</sub>O<sub>3</sub>NS | 283.3881 | 4 |
|  | Despropylprosulfocarb | C<sub>11</sub>H<sub>15</sub>ONS | 209.3094 | 5 |
|  | Prosulfocarb metabolite 2B | C<sub>16</sub>H<sub>22</sub>O<sub>9</sub>S | 390.4072 | 6 |
|  | Prosulfocarb metabolite 2B aglycone | C<sub>10</sub>H<sub>12</sub>O<sub>4</sub>S | 228.2664 | - |
|  | Prosulfocarb metabolite 2C | C<sub>15</sub>H<sub>18</sub>O<sub>10</sub> | 358.2980 | 6 |
|  | Prosulfocarb metabolite 2D | C<sub>16</sub>H<sub>22</sub>O<sub>8</sub>S | 374.4078 | 6 |
|  | Prosulfocarb metabolite 2D aglycone | C<sub>10</sub>H<sub>12</sub>O<sub>3</sub>S | 212.2670 | - |
|  | Prosulfocarb metabolite 2G | C<sub>20</sub>H<sub>31</sub>O<sub>7</sub>NS | 429.5295 | 6 |
|  | Hydroxylated prosulfocarb (2G aglycone) | C<sub>14</sub>H<sub>21</sub>O<sub>2</sub>NS | 267.3887 | - |
|  | Prosulf-OH malonylglucoside | C<sub>23</sub>H<sub>33</sub>O<sub>10</sub>NS | 515.5758 | - |
|  | GSH conjugate (“prosulf M15”) | C<sub>17</sub>H<sub>30</sub>O<sub>7</sub>N<sub>4</sub>S | 434.5095 | 4 |
|  | Cys conjugate (“prosulf M26”) | C<sub>10</sub>H<sub>20</sub>O<sub>3</sub>N<sub>2</sub>S | 248.3439 | Based on 7 |
|  | Deaminated cys conjugate (“prosulf M29”) | C<sub>10</sub>H<sub>19</sub>O<sub>4</sub>NS | 249.3286 | Based on 7 |
|  | Malonyl-cys conjugate (“prosulf M28”) | C<sub>13</sub>H<sub>22</sub>O<sub>6</sub>N<sub>2</sub>S | 334.3902 | Based on 8 |
|  | Deaminated cys-malonyl conjugate (“prosulf M29-mal”) | C<sub>13</sub>H<sub>21</sub>O<sub>7</sub>NS | 335.3750 | - |
| Pyroxasulfone | Pyroxasulfone | C<sub>12</sub>H<sub>14</sub>O<sub>4</sub>N<sub>3</sub>F<sub>5</sub>S | 391.3158 | - |
|  | Pyrazole sulphonic acid (pyrox M1) | C<sub>7</sub>H<sub>7</sub>O<sub>4</sub>N<sub>2</sub>F<sub>5</sub>S | 310.1999 | 8 |
|  | Desulphated pyrazole (pyrox M3) | C<sub>7</sub>H<sub>5</sub>O<sub>3</sub>N<sub>2</sub>F<sub>5</sub> | 260.1185 | 8 |
|  | Demethylated pyrazole (pyrox M25) | C<sub>6</sub>H<sub>5</sub>O<sub>4</sub>N<sub>2</sub>F<sub>5</sub>S | 296.1733 | 8 |
|  | Cysteine-pyrazole | C<sub>10</sub>H<sub>12</sub>O<sub>3</sub>N<sub>3</sub>F<sub>5</sub>S | 349.2791 | 7 |
|  | Malonyl-cysteine pyrazole | C<sub>13</sub>H<sub>14</sub>O<sub>6</sub>N<sub>3</sub>F<sub>5</sub>S | 435.3254 | 7 |
|  | Glucoside of isoxazolinone ring | C<sub>11</sub>H<sub>19</sub>O<sub>6</sub>NS | 293.3382 | 7 |
|  | Hydroxylated pyroxasulfone | C<sub>12</sub>H<sub>14</sub>O<sub>5</sub>N<sub>3</sub>F<sub>5</sub>S | 407.3152 | 9 |
|  | GSH conjugate (pyrox M15) | C<sub>15</sub>H<sub>24</sub>O<sub>7</sub>N<sub>4</sub>S | 404.4404 | 10 |
|  | Cys conjugate (pyrox M26) | C<sub>8</sub>H<sub>14</sub>O<sub>3</sub>N<sub>2</sub>S | 218.2748 | 7 |
|  | Deaminated cys conjugate (pyrox M29) | C<sub>8</sub>H<sub>13</sub>O<sub>4</sub>NS | 219.2595 | 7 |
|  | Malonyl-cys conjugate (pyrox M28) | C<sub>11</sub>H<sub>16</sub>O<sub>6</sub>N<sub>2</sub>S | 304.3211 | 8 |
|  | Glucoside of deaminated cys conjugate (pyrox M29-glc) | C<sub>14</sub>H<sub>23</sub>O<sub>9</sub>NS | 381.4004 | 7 |
| Bixlozone | Bixlozone | C<sub>12</sub>H<sub>13</sub>O<sub>2</sub>NCl<sub>2</sub> | 274.1435 | - |
|  | 5-Ketobixlozone, open-ring form (KBO) | C<sub>12</sub>H<sub>13</sub>O<sub>4</sub>NCl<sub>2</sub> | 306.1423 | 11 |
|  | KBO glucoside | C<sub>18</sub>H<sub>23</sub>O<sub>9</sub>NCl<sub>2</sub> | 468.2831 | 11 |
|  | Monohydroxylated bixlozone | C<sub>12</sub>H<sub>13</sub>O<sub>3</sub>NCl<sub>2</sub> | 290.1429 | 11 |
|  | Dihydroxylated bixlozone | C<sub>12</sub>H<sub>13</sub>O<sub>4</sub>NCl<sub>2</sub> | 306.1423 | 11 |
|  | Bixlozone mono-OH glucoside | C<sub>18</sub>H<sub>23</sub>O<sub>8</sub>NCl<sub>2</sub> | 452.2837 | 11 |
|  | Bixlozone mono-OH malonylglucoside | C<sub>21</sub>H<sub>25</sub>O<sub>11</sub>NCl<sub>2</sub> | 538.3300 | 11 |
|  | GSH conjugate (Cl displacement) | C<sub>22</sub>H<sub>29</sub>O<sub>8</sub>N<sub>4</sub>ClS | 545.0076 | 12 |
|  | GSH conjugate (to bix-OH) | C<sub>22</sub>H<sub>28</sub>O<sub>8</sub>N<sub>4</sub>Cl<sub>2</sub>S | 579.4525 | - |

<sup>a</sup> References: 1, Biswas & Hamilton (1969); 2, Abdollahi *et al.* (2021); 3, Lerch *et al.* (2003); 4, Horváth & Pulay (1980); 5, APVMA (2007); 6, EFSA (2007); 7, Tanetani *et al.* (2013b); 8, Lan *et al.* (2025); 9, Zhang *et al.* (2023); 10, Goggin *et al.* (2021); 11, Goggin *et al.* (2025); 12, Vencill *et al.* (1990).

### Chemicals

Formulated trifluralin (Trifluralin 480; 480 g L^-1^, Adama Australia, Sydney, Australia) was used both to treat annual ryegrass seedlings and as a standard for HR-LCMS analysis. Analytical standards of prosulfocarb; prosulfocarb sulphoxide; pyroxasulfone and metabolites M1 (Na salt) and M3; bixlozone; and 5-ketobixlozone were obtained from Merck Australia (Sydney, Australia); Beijing Yuyue Biological Technology Company (Beijing, China); Novachem (Melbourne, Australia); PM Separations (Brisbane, Australia); and Epichem (Perth, Australia), respectively. Commercial formulated herbicides were used for plant treatments with prosulfocarb (Prosulfocarb 800 EC; 800 g L^-1^, 4Farmers, Perth, Australia), pyroxasulfone (Sakura 850 WG; 850 g kg^-1^, Bayer Crop Science Australia, Melbourne, Australia) and bixlozone (Overwatch; 400 g L^-1^, FMC Ag Australia, Sydney, Australia).

### Plant material

Annual ryegrass populations with known resistance profiles and partially characterised herbicide metabolism capacity were used in the study. Populations SLR31 and #124-P4 were used as populations with an enhanced ability to metabolise trifluralin and hydroxylate bixlozone, respectively (Chen *et al*. 2018; Goggin *et al*. 2025). Populations M3/54-P4 and #255-P0 both exhibited high *in vitro* levels of pyroxasulfone-conjugating glutathione transferase (GST) activity (Goggin *et al*. 2024a), and population #255-P0 also has phenotypic resistance to prosulfocarb and prosulfocarb sulphoxide (Goggin *et al*. 2024b).

### Herbicide treatments

In our previous study on bixlozone metabolism, seeds were germinated on bixlozone-containing agar and the seedlings sampled after 10 d. This system could not be used for trifluralin, prosulfocarb and pyroxasulfone due to the dramatic inhibition of radicle and/or shoot growth caused by high concentrations of these herbicides, especially in susceptible populations, which made tissue sampling and extraction difficult. Therefore, seeds were germinated on herbicide-free agar (0.6% w/v) and incubated under low light (inside a brown paper bag) in a growth cabinet set at a 12-h day/night cycle of 25/15°C for 7 d. Seedlings were then transferred to 80-mL beakers containing 50 μM herbicide active ingredient in a volume of 20 mL water (allowing part of the shoot to have contact with the air), sealed with Parafilm and incubated under low light in the growth cabinet for 24 h. Herbicides were applied as the commercial formulations in the case of trifluralin, prosulfocarb, pyroxasulfone and bixlozone, and as the technical-grade active ingredient in the case of prosulfocarb sulphoxide. Following herbicide treatment, seedlings were rinsed well with deionised water, gently blotted dry and placed back onto herbicide-free agar for another 72 h under low light at 25/15°C day/night to allow herbicide metabolism to proceed.

### Metabolite extraction and analysis

Seedlings subjected to the above pulse-chase herbicide treatment were separated into two tissue types (radicles plus seeds and coleoptiles plus enclosed leaf tissue), and the fresh weight of each tissue recorded. Metabolites were extracted as described in Goggin *et al*. (2025) in water:acetonitrile:isopropanol (4:3:1) (Yasuor *et al*. 2010) and stored at -20°C until analysis by liquid chromatography-high resolution mass spectrometry (LC-HRMS).

LC-HRMS was performed on a Vanquish UHPLC system coupled to an Orbitrap Exploris 120 high-resolution mass spectrometer (Thermo Fisher Scientific, Waltham, MA, USA) as described in detail in Goggin *et al*. (2025). Briefly, 2 μL of each extract was injected onto a Hypersil Gold C18 column (1.9 μm, 100 × 2.1 mm id) (Thermo Fisher Scientific, Melbourne, Australia) and a mobile phase of 0.1% (v/v) formic acid in water (solvent A) and 0.1% (v/v) formic acid in acetonitrile (solvent B) was used to separate metabolites at a flow rate of 0.3 mL min^-1^. A gradient elution protocol of 5% solvent B held for 1 min, followed by a linear gradient of 5 – 95% solvent B over 11 min, followed by 95% solvent B held for 4 min was employed for all herbicides. Between each injection, the column was re-equilibrated for 6 min in 5% solvent B. HRMS analysis was initially performed in dual ionisation mode, full scan, with data-dependent MS2 over a scan range of *m/z* 150 – 800. In order to increase the chances of herbicide metabolite ions being selected for MS2, gas-phase fractionation was employed, with subsequent sample injections being analysed separately in positive and negative ionisation modes across a series of narrow mass ranges based on the *m/z* values of expected metabolites (Table 1).

Mass spectral data were analysed using FreeStyle 1.8 SP2 QF1 (v 1.8.65.0) (Thermo Fisher Scientific, Waltham, MA, USA). Based on the molecular formula of expected metabolites (Table 1), extracted ion chromatograms were generated and inspected for peak shape and area, retention time, predicted chemical formula (including isotope matching for bixlozone metabolites, i.e. ^35^Cl gives mass M and ^37^Cl gives M+2), *m/z* (the allowable mass error between observed and predicted *m/z* was ≤5 ppm) and MS2 spectra. The deduced chemical formulae of the MS2 product ions were checked for consistency with the precursor ion in terms of elemental composition. Prominent peaks with *m/z* values higher than that of the expected precursor ion were assessed for their potential to be sugar or organic acid conjugates, based on their predicted elemental composition and mass difference to the aglycone.

ChemDraw v20.0 (PerkinElmer Informatics, Waltham, MA, USA) was used to draw proposed metabolite structures. The fragmentation tool in ChemDraw was used to compare the expected mass of product ions with the masses observed in seedling extracts.

## Results

### LC-HRMS of herbicide standards

The chromatographic and mass spectral characteristics of pure herbicide standards and available metabolites are presented in Table 2. These were used to validate the presence of these compounds in extracts from herbicide-treated annual ryegrass seedlings.

**Table 2.** Chromatographic and mass spectral characteristics of herbicide and metabolite standards. All compounds except pyroxasulfone metabolites M1 and M3 were analysed in positive ionisation mode. 5-Ketobixlozone was only detected in the open-ring form (KBO). RT, retention time.

| **Standard** | **RT (min)** | **Precursor ion** |  | **Product ion(s)** |  |
|  |  | ***m/z*** | **Predicted formula** | ***m/z*** | **Predicted formula** |
|---|---|---|---|---|---|
| Trifluralin | 12.2 | 336.1166 | C<sub>13</sub>H<sub>17</sub>O<sub>4</sub>N<sub>3</sub>F<sub>3</sub> | 294.0694 | C<sub>10</sub>H<sub>11</sub>O<sub>4</sub>N<sub>3</sub>F<sub>3</sub> |
|  |  |  |  | 276.0587 | C<sub>10</sub>H<sub>9</sub>O<sub>3</sub>N<sub>3</sub>F<sub>3</sub> |
|  |  |  |  | 252.0224 | C<sub>7</sub>H<sub>5</sub>O<sub>4</sub>N<sub>3</sub>F<sub>3</sub> |
|  |  |  |  | 236.0274 | C<sub>7</sub>H<sub>5</sub>O<sub>3</sub>N<sub>3</sub>F<sub>3</sub> |
| Prosulfocarb | 11.5 | 252.1414 | C<sub>14</sub>H<sub>22</sub>ONS | 128.1070 | C<sub>7</sub>H<sub>14</sub>ON |
|  |  |  |  | 91.0543 | C<sub>7</sub>H<sub>7</sub> |
| Prosulfocarb sulphoxide | 8.4 | 268.1363 | C<sub>14</sub>H<sub>22</sub>O<sub>2</sub>NS | 128.1070 | C<sub>7</sub>H<sub>14</sub>ON |
|  |  |  |  | 123.0262 | C<sub>7</sub>H<sub>7</sub>S |
| Pyroxasulfone | 9.5 | 392.0697 | C<sub>12</sub>H<sub>15</sub>O<sub>4</sub>N<sub>3</sub>F<sub>5</sub>S | 229.0393 | C<sub>7</sub>H<sub>6</sub>ON<sub>2</sub>F<sub>5</sub> |
|  |  |  |  | 179.0426 | C<sub>6</sub>H<sub>6</sub>ON<sub>2</sub>F<sub>3</sub> |
|  |  |  |  | 159.0365 | C<sub>6</sub>H<sub>5</sub>ON<sub>2</sub>F<sub>2</sub> |
| Pyroxasulfone M1 Na salt | 4.1 | 308.9969 ([M-H]<sup>-</sup>) | C<sub>7</sub>H<sub>6</sub>O<sub>4</sub>N<sub>2</sub>F<sub>5</sub>S | 225.0293 | C<sub>4</sub>H<sub>6</sub>O<sub>3</sub>N<sub>2</sub>F<sub>5</sub> |
|  |  |  |  | 79.9574 | Unknown |
| Pyroxasulfone M3 | 7.8 | 259.0147 ([M-H]<sup>-</sup>) | C<sub>15</sub>H<sub>19</sub>O<sub>4</sub> | 195.0186 | C<sub>3</sub>H<sub>4</sub>O<sub>2</sub>N<sub>2</sub>F<sub>5</sub> |
|  |  |  |  | 165.0281 | C<sub>2</sub>H<sub>5</sub>O<sub>2</sub>N<sub>2</sub>F<sub>4</sub> |
| Bixlozone | 9.9 | 274.0394 | C<sub>12</sub>H<sub>14</sub>O<sub>2</sub>NCl<sub>2</sub> | 158.9762 | C<sub>7</sub>H<sub>5</sub>Cl<sub>2</sub> |
| KBO | 7.9 | 306.0294 | C<sub>12</sub>H<sub>14</sub>O<sub>4</sub>NCl<sub>2</sub> | 158.9762 | C<sub>7</sub>H<sub>5</sub>Cl<sub>2</sub> |

### Identification of trifluralin metabolites

Many trifluralin metabolites were not selected for fragmentation under the data-dependent acquisition method used, and gas-phase fractionation was routinely required to confirm that precursor ions matching the required molecular formula had appropriate fragmentation patterns. Extracts of trifluralin-treated annual ryegrass seedlings yielded MS2-validated identification of parent trifluralin and its single-reduced, single-reduced plus single-dealkylated, GSH conjugated, and hydroxylated forms (Table 3). The product ions from fragmentation of the hydroxylated metabolites revealed that hydroxylation occurs on either an alkyl chain (transition *m/z* 352 → 334) or the aromatic ring (352 → 100) (Table 3; Fig. 1A, B). No compounds with masses and formulae corresponding to hydroxylated derivatives of the reduced/dealkylated metabolites were detected. Hydroxylated trifluralin appeared to be conjugated to malonylglucose, based on observed mass gains of 248 (162+86) to the aglycone (*m/z* 352, yielding *m/z* 600); to an unknown compound at *m/z* 728, and to malonyldiglucose (*m/z* 762: 352+162+162+86) (Table 3). In the extracted ion chromatograms, the fact that the retention times of many of the hydroxylated trifluralin peaks at *m/z* 352 matched those of the larger conjugates indicates that the conjugating groups were cleaved from the aglycones in MS1 (Fig. 2A). Therefore, it is also possible that some of the malonyl-(di)glucosylated metabolites represent fragments of larger, more complex conjugates that have not been identified.

**Table 3.** Trifluralin metabolites detected in annual ryegrass seedlings and validated by MS2.

| **Metabolite** | **RT (min)** | **Ionisation mode and adduct** | **Precursor ion** |  | **Product ion(s)** |  |
|  |  |  | ***m/z*** | **Predicted formula and structure** | ***m/z*** | **Predicted formula** |
|---|---|---|---|---|---|---|
| Single dealkylated+ single reduced | 10.6 | Positive [M+H]<sup>+</sup> | 264.0956 | C<sub>10</sub>H<sub>13</sub>O<sub>2</sub>N<sub>3</sub>F<sub>3</sub> | 206.0536 | C<sub>7</sub>H<sub>7</sub>ON<sub>3</sub>F<sub>3</sub> |
|  |  |  |  |  | 190.0591 | C<sub>7</sub>H<sub>7</sub>N<sub>3</sub>F<sub>3</sub> |
| Single reduced | 12.0 | Positive [M+H]<sup>+</sup> | 306.1427 | C<sub>13</sub>H<sub>19</sub>O<sub>2</sub>N<sub>3</sub>F<sub>3</sub> | 272.1364 | C<sub>13</sub>H<sub>17</sub>N<sub>3</sub>F<sub>3</sub> |
|  |  |  |  |  | 260.1016 | C<sub>11</sub>H<sub>13</sub>ON<sub>3</sub>F<sub>3</sub> |
|  |  |  |  |  | 202.0586 | C<sub>8</sub>H<sub>7</sub>N<sub>3</sub>F<sub>3</sub> |
| Parent trifluralin | 12.2 | Positive [M+H]<sup>+</sup> | 336.1169 | C<sub>13</sub>H<sub>17</sub>O<sub>4</sub>N<sub>3</sub>F<sub>3</sub> | 294.0697 | C<sub>10</sub>H<sub>11</sub>O<sub>4</sub>N<sub>3</sub>F<sub>3</sub> |
|  |  |  |  |  | 252.0217 | C<sub>7</sub>H<sub>5</sub>O<sub>4</sub>N<sub>3</sub>F<sub>3</sub> |
|  |  |  |  |  | 236.0273 | C<sub>10</sub>H<sub>4</sub>O<sub>2</sub>N<sub>3</sub>F<sub>3</sub> |
| Alkyl-OH trifluralin | 8 – 11 | Positive [M+H]<sup>+</sup> | 352.1118 | C<sub>13</sub>H<sub>17</sub>O<sub>5</sub>N<sub>3</sub>F<sub>3</sub> | 334.1011 | C<sub>13</sub>H<sub>15</sub>O<sub>4</sub>N<sub>3</sub>F<sub>3</sub> |
|  |  |  |  |  | 292.0543 | C<sub>10</sub>H<sub>9</sub>O<sub>4</sub>N<sub>3</sub>F<sub>3</sub> |
|  |  |  |  |  | 232.0329 | C<sub>8</sub>H<sub>5</sub>O<sub>2</sub>N<sub>3</sub>F<sub>3</sub> |
|  |  |  |  |  | 160.0371 | C<sub>7</sub>H<sub>5</sub>NF<sub>3</sub> |
| Aryl-OH trifluralin | 7.0 | Positive [M+H]<sup>+</sup> | 352.1118 | C<sub>13</sub>H<sub>17</sub>O<sub>5</sub>N<sub>3</sub>F<sub>3</sub> | 100.1121 | C<sub>6</sub>H<sub>14</sub>N |
|  |  |  |  |  | 58.0652 | C<sub>3</sub>H<sub>8</sub>N |
| Trifluralin-GSH | 8.4 | Positive [M+H]<sup>+</sup> | 643.2004 | C<sub>23</sub>H<sub>34</sub>O<sub>10</sub>N<sub>6</sub>F<sub>3</sub>S | 514.1590 | C<sub>18</sub>H<sub>27</sub>O<sub>7</sub>N<sub>5</sub>F<sub>3</sub>S |
|  |  |  |  |  | 124.0064 | C<sub>2</sub>H<sub>6</sub>O<sub>3</sub>NS |
| Alkyl-OH malonyl-glucoside | 8 – 9 | Positive [M+H]<sup>+</sup> | 600.1646 | C<sub>22</sub>H<sub>29</sub>O<sub>13</sub>N<sub>3</sub>F<sub>3</sub> | 352.1114 | C<sub>13</sub>H<sub>17</sub>O<sub>5</sub>N<sub>3</sub>F<sub>3</sub> |
|  |  |  |  |  | 334.1008 | C<sub>13</sub>H<sub>15</sub>O<sub>4</sub>N<sub>3</sub>F<sub>3</sub> |
|  |  |  |  |  | 292.0543 | C<sub>10</sub>H<sub>9</sub>O<sub>4</sub>N<sub>3</sub>F<sub>3</sub> |
| Aryl-OH unknown conjugate | 7.0 | Positive [M+H]<sup>+</sup> | 728.2113 | C<sub>28</sub>H<sub>37</sub>O<sub>16</sub>N<sub>3</sub>F<sub>3</sub><br>Structure not shown | 352.1114 | C<sub>13</sub>H<sub>17</sub>O<sub>5</sub>N<sub>3</sub>F<sub>3</sub> |
|  |  |  |  |  | 100.1121 | C<sub>6</sub>H<sub>14</sub>N |
| Alkyl-OH malonyl-diglucoside | 7.9 | Positive [M+H]<sup>+</sup> | 762.2169 | C<sub>28</sub>H<sub>39</sub>O<sub>18</sub>N<sub>3</sub>F<sub>3</sub><br>Structure not shown | 352.1114 | C<sub>13</sub>H<sub>17</sub>O<sub>5</sub>N<sub>3</sub>F<sub>3</sub> |
|  |  |  |  |  | 334.1008 | C<sub>13</sub>H<sub>15</sub>O<sub>4</sub>N<sub>3</sub>F<sub>3</sub> |
|  |  |  |  |  | 292.0543 | C<sub>10</sub>H<sub>9</sub>O<sub>4</sub>N<sub>3</sub>F<sub>3</sub> |

**Fig. 1.**
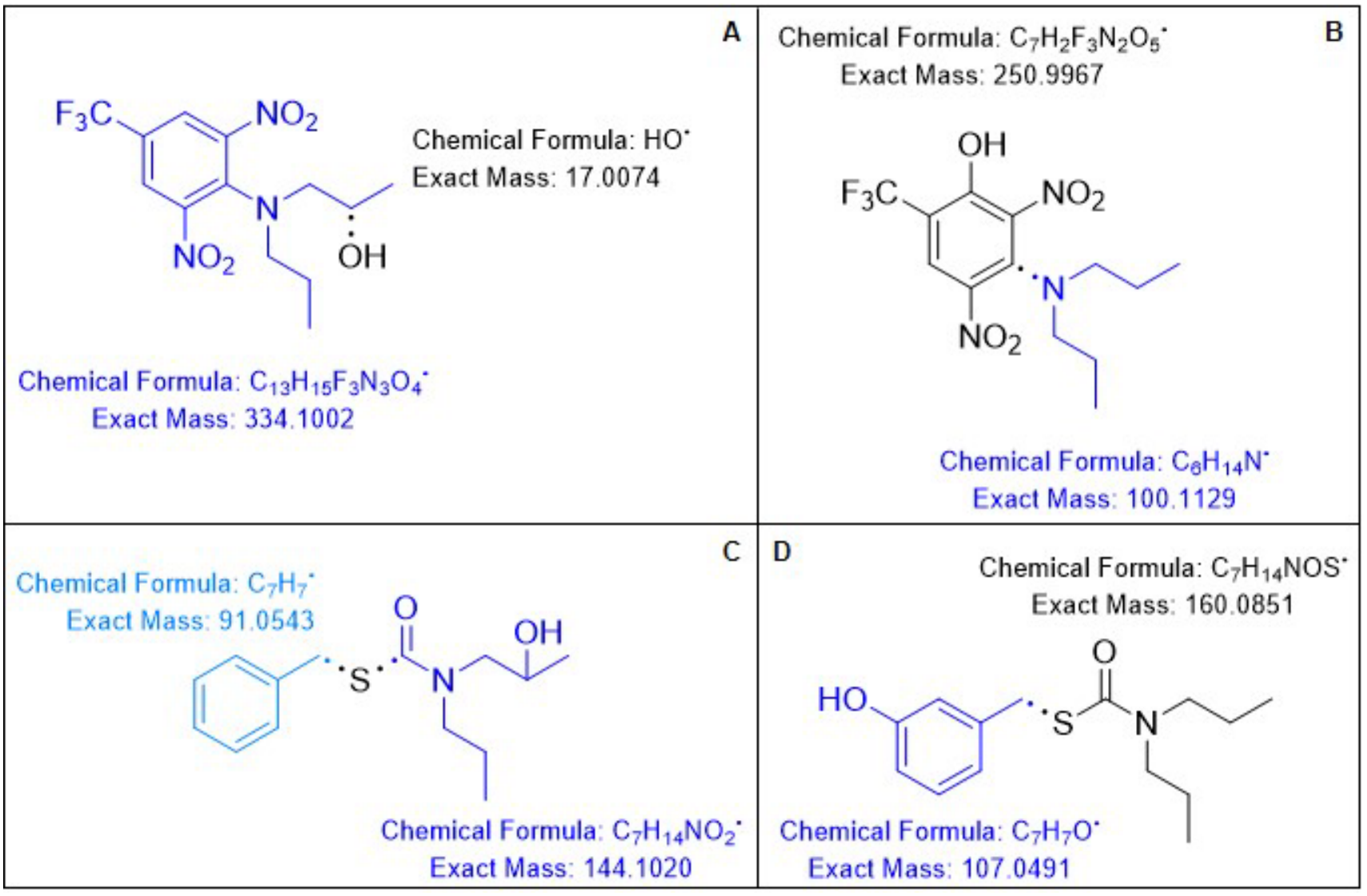
Fragmentation of hydroxylated herbicide metabolites as predicted by ChemDraw v20.0. Fragments detected in MS2 spectra of annual ryegrass seedling extracts are shown in shades of blue. (A) Alkyl-hydroxylated trifluralin; (B) aryl-hydroxylated trifluralin; (C) alkyl-hydroxylated prosulfocarb; (D) aryl-hydroxylated prosulfocarb. In each case, only one of the possible positional isomers is shown.

**Fig. 2.**
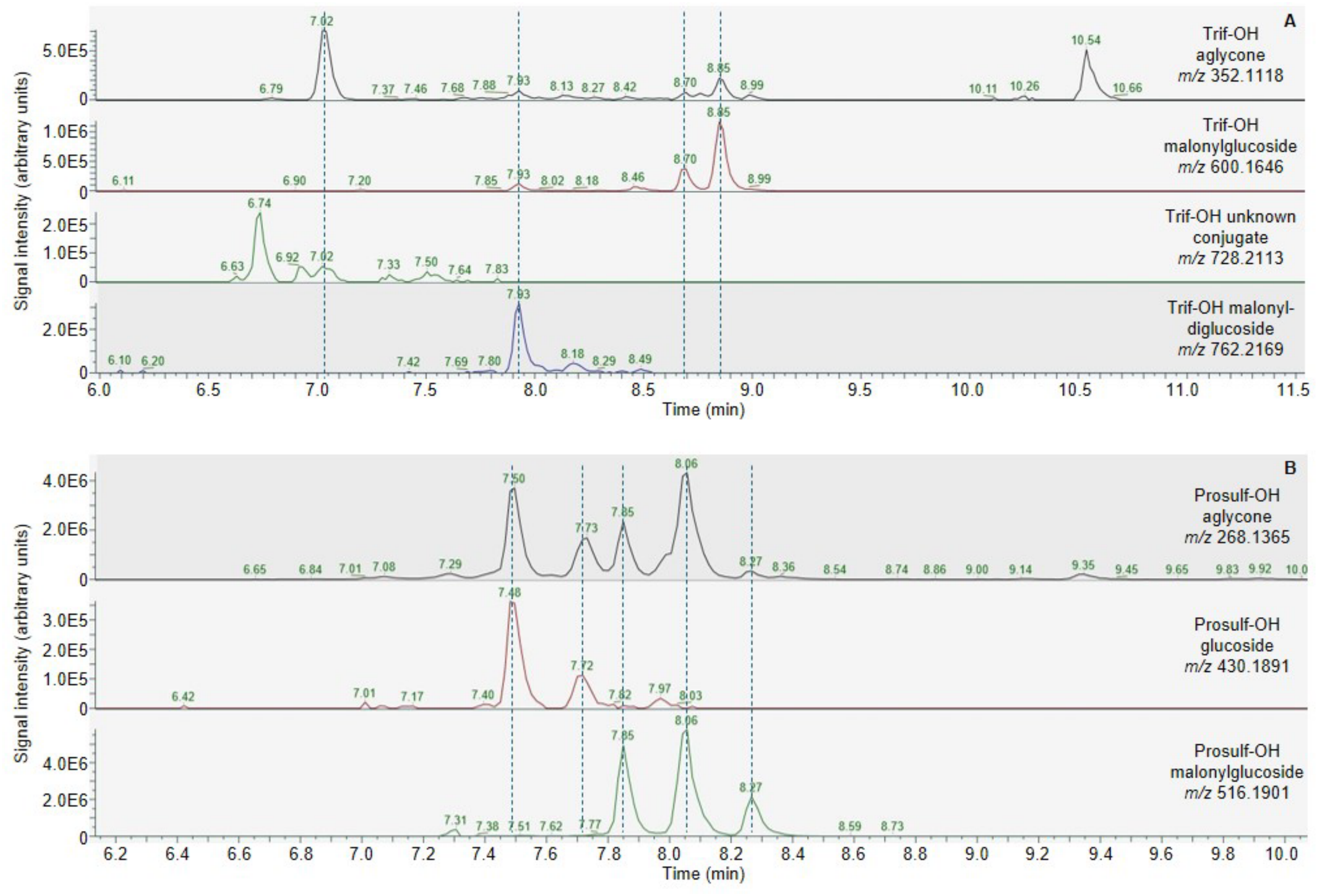
Extracted ion chromatograms of hydroxylated derivatives of (A) trifluralin and (B) prosulfocarb alongside the extracted ion chromatograms of their putative conjugates. Dashed vertical lines indicate where the retention times of aglycones and conjugates are matched.

### Identification of prosulfocarb metabolites

Sixteen metabolites in addition to parent prosulfocarb were identified in annual ryegrass seedlings, including despropyl prosulfocarb, metabolites 2B and 2D and their aglycones, a malonated version of metabolite 2D, the prosulfocarb GSH conjugate and derivatives, and the conjugates of hydroxylated prosulfocarb (Table 4). As was the case for trifluralin, hydroxylation occurred on both the alkyl chain (transition *m/z* 268 → 144, 91) and the aromatic ring (268 → 107) (Table 4; Fig. 1C, D). The main conjugation pathway for hydroxylated prosulfocarb appeared to be glucosylation and malonylglucosylation, with the peaks at *m/z* 430 (transitions 430 → 268 → 144, 91) and *m/z* 516 (transitions 516 → 268 → 144, 91 or 516 → 268 → 107) having identical retention times to the major peaks at *m/z* 268 (Fig. 2B). Similarly, the aglycone of metabolite 2D was found at retention times of both 6.2 min and 5.8 min, with 5.8 min being the retention time of the glucosylated compound, and 6.2 min being that of the malonylglucoside (Table 4; Fig. 3A). Prosulfocarb sulphoxide could be detected with MS2 validation (transition 268 → 123) at extremely low levels, whilst prosulfocarb sulphone was present only at trace levels, if at all, and could not be validated by MS2. In seedlings treated directly with prosulfocarb sulphoxide, the GSH conjugate and its derivatives were detected, as would be expected if prosulfocarb follows the same glutathionylation pathway as EPTC (Horváth and Pulay 1980). Metabolite 2B and its aglycone were also present in prosulfocarb sulphoxide-treated seedlings, which is plausible when the structures of the sulphoxide and metabolite 2B are compared (Table 4). Unexpectedly, however, metabolite 2D, apparently derived from parent prosulfocarb (Table 4), was also a prominent metabolite in seedlings that had been treated with prosulfocarb sulphoxide.

**Table 4.** Prosulfocarb metabolites detected in annual ryegrass seedlings and validated by MS2.

| **Metabolite** | **RT (min)** | **Ionisation mode and adduct** | **Precursor ion** |  | **Product ion(s)** |  |
|  |  |  | ***m/z*** | **Predicted formula/structure** | ***m/z*** | **Predicted formula** |
|---|---|---|---|---|---|---|
| Despropyl-prosulfocarb | 9.3 | Positive [M+H]<sup>+</sup> | 210.0948 | C<sub>11</sub>H<sub>16</sub>ONS | 91.0543 | C<sub>7</sub>H<sub>7</sub> |
| Metabolite 2D aglycone | 6.2 | Positive [M+H]<sup>+</sup> | 213.0580 | C<sub>10</sub>H<sub>13</sub>O<sub>3</sub>S | 91.0543 | C<sub>7</sub>H<sub>7</sub> |
|  | 5.8 | Positive [M+H]<sup>+</sup> | 213.0580 | C<sub>10</sub>H<sub>13</sub>O<sub>3</sub>S<br>As above | 91.0543 | C<sub>7</sub>H<sub>7</sub> |
| Metabolite 2B aglycone | 4.1 | Positive [M+H]<sup>+</sup> | 229.0528 | C<sub>10</sub>H<sub>13</sub>O<sub>4</sub>S | 91.0543 | C<sub>7</sub>H<sub>7</sub> |
| Prosulfocarb “M26” | 5.8 | Positive [M+H]<sup>+</sup> | 249.1267 | C<sub>10</sub>H<sub>21</sub>O<sub>3</sub>N<sub>2</sub>S | 232.1011 | C<sub>10</sub>H<sub>18</sub>O<sub>3</sub>NS |
|  |  |  |  |  | 128.1070 | C<sub>7</sub>H<sub>14</sub>ON |
|  |  |  |  |  | 86.0601 | C<sub>4</sub>H<sub>8</sub>ON |
| Prosulfocarb “M29” | 6.3 | Positive [M+H]<sup>+</sup> | 250.1108 | C<sub>10</sub>H<sub>20</sub>O<sub>4</sub>NS | 128.1070 | C<sub>7</sub>H<sub>14</sub>ON |
|  |  |  |  |  | 86.0601 | C<sub>4</sub>H<sub>8</sub>ON |
| Parent prosulfocarb | 11.5 | Positive [M+H]<sup>+</sup> | 252.1413 | C<sub>14</sub>H<sub>22</sub>ONS | 128.1070 | C<sub>7</sub>H<sub>14</sub>ON |
|  |  |  |  |  | 91.0543 | C<sub>7</sub>H<sub>7</sub> |
| Prosulfocarb sulphoxide | 8.4 | Positive [M+H]<sup>+</sup> | 268.1365 | C<sub>14</sub>H<sub>22</sub>O<sub>2</sub>NS | 128.1070 | C<sub>7</sub>H<sub>14</sub>ON |
|  |  |  |  |  | 123.0263 | C<sub>7</sub>H<sub>7</sub>S |
| Alkyl-OH prosulfocarb | 7–9.5 | Positive [M+H]<sup>+</sup> | 268.1365 | C<sub>14</sub>H<sub>22</sub>O<sub>2</sub>NS | 144.1020 | C<sub>7</sub>H<sub>14</sub>O<sub>2</sub>N |
|  |  |  |  |  | 91.0543 | C<sub>7</sub>H<sub>7</sub> |
| Aryl-OH prosulfocarb | 8 – 10 | Positive [M+H]<sup>+</sup> | 268.1365 | C<sub>14</sub>H<sub>22</sub>O<sub>2</sub>NS | 107.0493 | C<sub>7</sub>H<sub>7</sub>O |
| Prosulfocarb “M28” | 7.0 | Positive [M+H]<sup>+</sup> | 335.1272 | C<sub>13</sub>H<sub>23</sub>O<sub>6</sub>N<sub>2</sub>S | 190.0170 | C<sub>6</sub>H<sub>8</sub>O<sub>4</sub>NS |
|  |  |  |  |  | 162.0948 | C<sub>7</sub>H<sub>16</sub>ONS |
|  |  |  |  |  | 128.1070 | C<sub>7</sub>H<sub>14</sub>ON |
|  |  |  |  |  | 86.0601 | C<sub>4</sub>H<sub>8</sub>ON |
| Prosulfocarb “malonyl-M29” | 7.6 | Positive [M+H]<sup>+</sup> | 336.1111 | C<sub>13</sub>H<sub>22</sub>O<sub>7</sub>NS | 232.1000 | C<sub>10</sub>H<sub>18</sub>O<sub>3</sub>NS |
|  |  |  |  |  | 128.1070 | C<sub>7</sub>H<sub>14</sub>ON |
|  |  |  |  |  | 86.0601 | C<sub>4</sub>H<sub>8</sub>ON |
| Metabolite 2D | 5.8 | Negative [M-H]<sup>-</sup> | 373.0956 | C<sub>16</sub>H<sub>21</sub>O<sub>8</sub>S | 249.0620 | C<sub>9</sub>H<sub>13</sub>O<sub>8</sub> |
|  |  |  |  |  | 123.0274 | Unknown |
|  |  |  |  |  | 87.0088 | Unknown |
| Metabolite 2B | 4.1 | Positive [M+H]<sup>+</sup> | 391.1057 | C<sub>16</sub>H<sub>23</sub>O<sub>9</sub>S | 229.0530 | C<sub>10</sub>H<sub>13</sub>O<sub>4</sub>S |
|  |  |  |  |  | 91.0543 | C<sub>7</sub>H<sub>7</sub> |
| Alkyl-OH glucoside | 7.5 | Positive [M+H]<sup>+</sup> | 430.1894 | C<sub>20</sub>H<sub>32</sub>O<sub>7</sub>NS | 268.1367 | C<sub>14</sub>H<sub>22</sub>O<sub>2</sub>NS |
|  |  |  |  |  | 144.1020 | C<sub>7</sub>H<sub>14</sub>O<sub>2</sub>N |
|  |  |  |  |  | 91.0543 | C<sub>7</sub>H<sub>7</sub> |
| Prosulfocarb “M15” | 5.9 | Positive [M+H]<sup>+</sup> | 435.1907 | C<sub>17</sub>H<sub>31</sub>O<sub>7</sub>N<sub>4</sub>S | 306.1483 | C<sub>12</sub>H<sub>24</sub>O<sub>4</sub>N<sub>3</sub>S |
|  |  |  |  |  | 203.1213 | C<sub>9</sub>H<sub>19</sub>ON<sub>2</sub>S |
|  |  |  |  |  | 128.1070 | C<sub>7</sub>H<sub>14</sub>ON |
|  |  |  |  |  | 86.0601 | C<sub>4</sub>H<sub>8</sub>ON |
| Malonyl-metabolite 2D | 6.2 | Positive [M+H]<sup>+</sup> | 461.1112 | C<sub>19</sub>H<sub>24</sub>O<sub>11</sub>S | 213.0580 | C<sub>10</sub>H<sub>13</sub>O<sub>3</sub>S |
|  |  |  |  |  | 91.0543 | C<sub>7</sub>H<sub>7</sub> |
| Alkyl-OH malonyl-glucoside | 7 – 8 | Positive [M+H]<sup>+</sup> | 516.1901 | C<sub>23</sub>H<sub>34</sub>O<sub>10</sub>NS<br>Structure not shown | 268.1366 | C<sub>14</sub>H<sub>22</sub>O<sub>2</sub>NS |
|  |  |  |  |  | 144.1020 | C<sub>7</sub>H<sub>14</sub>O<sub>2</sub>N |
|  |  |  |  |  | 91.0543 | C<sub>7</sub>H<sub>7</sub> |
| Aryl-OH malonyl-glucoside | 8.3 | Positive [M+H]<sup>+</sup> | 516.1901 | C<sub>23</sub>H<sub>34</sub>O<sub>10</sub>NS | 268.1366 | C<sub>14</sub>H<sub>22</sub>O<sub>2</sub>NS |
|  |  |  |  |  | 107.0493 | C<sub>7</sub>H<sub>7</sub>O |

**Fig. 3.**
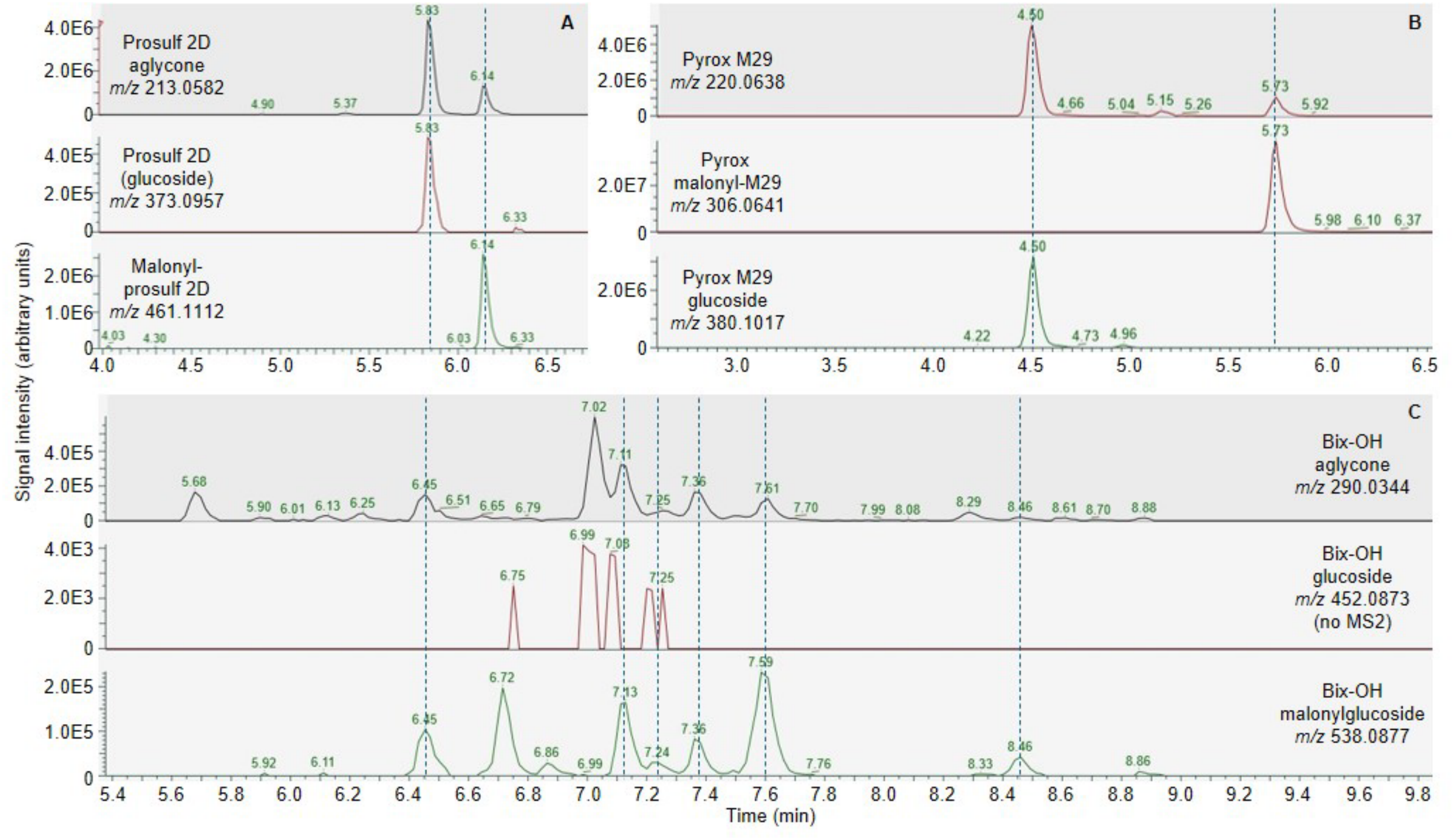
Extracted ion chromatograms of (A) derivatives of prosulfocarb metabolite 2D, (B) the aglycone and conjugates of pyroxasulfone metabolite M29 and (C) hydroxylated bixlozone aglycone and conjugates. Dashed vertical lines indicate where the retention times of aglycones and conjugates are matched.

### Identification of pyroxasulfone metabolites

As observed in Tanetani *et al*. (2013b), pyroxasulfone was predominantly conjugated to GSH and then further metabolised; however, in the current study, the full GSH conjugate was detected alongside its derivatives (Table 5). The cleaved pyrazole and isoxazolinone rings, and/or conjugates of these (Table 5), were also present at lower levels, whilst metabolites M3 and M25, respectively the desulphated and demethylated derivatives of the pyrazole ring, could not be reliably detected. Trace levels of a compound with the mass of hydroxylated pyroxasulfone were found, but could not be validated by MS2. Metabolite M29, one of the downstream metabolites resulting from GSH conjugation of pyroxasulfone, was present at retention times of 5.7 and 4.5 min, identical to those of its malonyl and glucosyl conjugates, respectively (Fig. 3B). This indicates that the conjugates of pyroxasulfone metabolite M29 are cleaved in MS1, as was observed for various conjugates of trifluralin, prosulfocarb (Fig. 2; 3A) and bixlozone (see below and Fig. 3C) metabolites.

**Table 5.** Pyroxasulfone metabolites detected in annual ryegrass seedlings and validated by MS2.

| **Metabolite** | **RT (min)** | **Ionisation mode and adduct** | **Precursor ion** |  | **Product ion(s)** |  |
|  |  |  | ***m/z*** | **Predicted formula /structure** | ***m/z*** | **Predicted formula** |
|---|---|---|---|---|---|---|
| Pyroxasulfone M26 | 2.6 | Positive [M+H]<sup>+</sup> | 219.0797 | C<sub>8</sub>H<sub>15</sub>O<sub>3</sub>N<sub>2</sub>S | 202.0535 | C<sub>8</sub>H<sub>12</sub>O<sub>3</sub>NS |
|  |  |  |  |  | 186.0582 | C<sub>8</sub>H<sub>12</sub>O<sub>2</sub>NS |
|  |  |  |  |  | 173.0744 | C<sub>7</sub>H<sub>13</sub>ON<sub>2</sub>S |
|  |  |  |  |  | 132.0479 | C<sub>5</sub>H<sub>10</sub>ONS |
|  |  |  |  |  | 120.0119 | C<sub>3</sub>H<sub>6</sub>O<sub>2</sub>NS |
| Pyroxasulfone M29 | 5.7 | Positive [M+H]<sup>+</sup> | 220.0638 | C<sub>8</sub>H<sub>14</sub>O<sub>4</sub>NS | 202.0533 | C<sub>8</sub>H<sub>12</sub>O<sub>3</sub>NS |
|  |  |  |  |  | 174.0583 | C<sub>7</sub>H<sub>12</sub>O<sub>2</sub>NS |
|  |  |  |  |  | 132.0477 | C<sub>5</sub>H<sub>10</sub>ONS |
|  |  |  |  |  | 120.9954 | C<sub>3</sub>H<sub>5</sub>O<sub>3</sub>S |
|  | 4.5 | Positive [M+H]<sup>+</sup> | 220.0638 | C<sub>8</sub>H<sub>14</sub>O<sub>4</sub>NS<br>As above | 202.0533 | C<sub>8</sub>H<sub>12</sub>O<sub>3</sub>NS |
|  |  |  |  |  | 174.0583 | C<sub>7</sub>H<sub>12</sub>O<sub>2</sub>NS |
|  |  |  |  |  | 132.0477 | C<sub>5</sub>H<sub>10</sub>ONS |
|  |  |  |  |  | 120.9954 | C<sub>3</sub>H<sub>5</sub>O<sub>3</sub>S |
| Isoxazolinone-glucoside | 3.4 | Positive [M+H]<sup>+</sup> | 294.1009 | C<sub>11</sub>H<sub>20</sub>O<sub>6</sub>NS | 132.0477 | C<sub>5</sub>H<sub>10</sub>ONS |
| Pyroxasulfone M28 | 5.2 | Positive [M+H]<sup>+</sup> | 305.0802 | C<sub>11</sub>H<sub>17</sub>O<sub>6</sub>N<sub>2</sub>S | 206.0122 | C<sub>6</sub>H<sub>7</sub>O<sub>6</sub>S |
|  |  |  |  |  | 174.0389 | C<sub>8</sub>H<sub>12</sub>O<sub>3</sub>NS |
|  |  |  |  |  | 132.0477 | C<sub>5</sub>H<sub>10</sub>ONS |
|  |  |  |  |  | 120.9957 | C<sub>3</sub>H<sub>5</sub>O<sub>3</sub>S |
| Pyroxasulfone malonyl-M29 | 5.7 | Positive [M+H]<sup>+</sup> | 306.0642 | C<sub>11</sub>H<sub>16</sub>O<sub>7</sub>NS | 206.9956 | C<sub>6</sub>H<sub>7</sub>O<sub>6</sub>S |
|  |  |  |  |  | 202.0532 | C<sub>8</sub>H<sub>12</sub>O<sub>3</sub>NS |
|  |  |  |  |  | 174.0583 | C<sub>7</sub>H<sub>12</sub>O<sub>2</sub>NS |
|  |  |  |  |  | 120.9953 | C<sub>3</sub>H<sub>5</sub>O<sub>3</sub>S |
| Pyroxasulfone M1 | 5.5 | Negative [M-H]<sup>-</sup> | 308.9969 | C<sub>7</sub>H<sub>6</sub>O<sub>4</sub>N<sub>2</sub>F<sub>5</sub>S | 259.0005 | C<sub>6</sub>H<sub>6</sub>O<sub>4</sub>N<sub>2</sub>F<sub>3</sub>S |
|  |  |  |  |  | 195.0387 | C<sub>3</sub>H<sub>7</sub>O<sub>3</sub>N<sub>2</sub>F<sub>4</sub> |
|  |  |  |  |  | 80.9652 | Unknown |
|  |  |  |  |  | 79.9574 | Unknown |
| Pyroxasulfone M29-glc | 4.5 | Negative [M-H]<sup>-</sup> | 380.1016 | C<sub>11</sub>H<sub>16</sub>O<sub>7</sub>NS | 130.0332 | Unknown |
|  |  |  |  |  | 71.9914 | Unknown |
| Parent pyroxasulfone | 9.5 | Positive [M+H]<sup>+</sup> | 392.0698 | C<sub>12</sub>H<sub>15</sub>O<sub>4</sub>N<sub>3</sub>F<sub>5</sub>S | 229.0396 | C<sub>7</sub>H<sub>6</sub>ON<sub>2</sub>F<sub>5</sub> |
|  |  |  |  |  | 179.0426 | C<sub>6</sub>H<sub>6</sub>ON<sub>2</sub>F<sub>3</sub> |
|  |  |  |  |  | 159.0370 | C<sub>6</sub>H<sub>5</sub>ON<sub>2</sub>F<sub>2</sub> |
| Pyroxasulfone M15 | 4.3 | Positive [M+H]<sup>+</sup> | 405.1438 | C<sub>15</sub>H<sub>25</sub>O<sub>7</sub>N<sub>4</sub>S | 276.1007 | C<sub>10</sub>H<sub>18</sub>O<sub>4</sub>N<sub>3</sub>S |
|  |  |  |  |  | 243.0797 | C<sub>10</sub>H<sub>15</sub>O<sub>3</sub>N<sub>2</sub>S |
|  |  |  |  |  | 173.0739 | C<sub>7</sub>H<sub>13</sub>ON<sub>2</sub>S |
| Pyroxasulfone malonylcysteinyl-M1 | 7.1 | Positive [M+H]<sup>+</sup> | 436.0598 | C<sub>13</sub>H<sub>15</sub>O<sub>6</sub>N<sub>3</sub>F<sub>5</sub>S | 229.0399 | C<sub>7</sub>H<sub>6</sub>ON<sub>2</sub>F<sub>5</sub> |
|  |  |  |  |  | 179.0425 | C<sub>6</sub>H<sub>6</sub>ON<sub>2</sub>F<sub>3</sub> |
|  |  |  |  |  | 159.0365 | C<sub>6</sub>H<sub>5</sub>ON<sub>2</sub>F<sub>2</sub> |

### Identification of bixlozone metabolites

The same set of metabolites as identified in Goggin *et al*. (2025), which used seedlings germinated on bixlozone-containing agar, was identified in the current study using the pulse-chase treatment system (Table 6). Although simple glucose conjugates of hydroxylated bixlozone (*m/z* 452) were scarce and could usually not be validated by MS2, peaks in the extracted ion chromatograms at *m/z* 454 (corresponding to C18H23O8N^35^Cl^37^Cl) helped to strengthen the assignment of these metabolites. Much larger peaks at *m/z* 538 with transitions of 538 → 290 → 159 indicated the dominant presence of malonylglucosides (290+162+86 = 538), and, as was the case for prosulfocarb, the retention times of these peaks corresponded with those of the aglycones at *m/z* 290, indicating loss of the conjugate in MS1 (Fig. 3C). No GSH conjugates of bixlozone, or their derivatives, were detected in annual ryegrass. Due to the heavy malonylglucosidation of the hydroxylated bixlozone compounds and the lack of aglycone standards, it was not possible to assign particular hydroxylation positions to particular peaks (e.g. hydroxymethyl bixlozone vs. 5-OH bixlozone in the compounds with MS2 fragments of *m/z* 159; or the three different hydroxylation positions available on the aromatic ring in the compounds with MS2 fragments of *m/z* 175). It is also possible that some of the malonylglucosylated compounds represent partial MS1 fragmentation of more complicated sugar/organic acid conjugates which have not been identified.

**Table 6.** Bixlozone metabolites detected in annual ryegrass seedlings and validated by MS2.

| **Metabolite** | **RT (min)** | **Ionisation mode and adduct** | **Precursor ion** |  | **Product ion(s)** |  |
|  |  |  | ***m/z*** | **Predicted formula** | ***m/z*** | **Predicted formula** |
|---|---|---|---|---|---|---|
| Parent bixlozone | 9.9 | Positive [M+H]<sup>+</sup> | 274.0395 | C<sub>12</sub>H<sub>14</sub>O<sub>2</sub>NCl<sub>2</sub> | 158.9763 | C<sub>7</sub>H<sub>5</sub>Cl<sub>2</sub> |
| Isoxazolinone-OH bixlozone | 7 – 9 | Positive [M+H]<sup>+</sup> | 290.0344 | C<sub>12</sub>H<sub>14</sub>O<sub>3</sub>NCl<sub>2</sub><br>5-Hydroxybixlozone<br>Hydroxymethylbixlozone | 158.9763 | C<sub>7</sub>H<sub>5</sub>Cl<sub>2</sub> |
| Aryl-OH bixlozone | 6 – 7 | Positive [M+H]<sup>+</sup> | 290.0344 | C<sub>12</sub>H<sub>14</sub>O<sub>3</sub>NCl<sub>2</sub> | 174.9712 | C<sub>7</sub>H<sub>5</sub>OCl<sub>2</sub> |
| 5-Keto-bixlozone (open ring) | 7.9 | Positive [M+H]<sup>+</sup> | 306.0294 | C<sub>12</sub>H<sub>14</sub>O<sub>4</sub>NCl<sub>2</sub> | 158.9763 | C<sub>7</sub>H<sub>5</sub>Cl<sub>2</sub> |
| 5-Keto-bixlozone glucoside | 7.2 | Positive [M+H]<sup>+</sup> | 468.0825 | C<sub>18</sub>H<sub>24</sub>O<sub>9</sub>NCl<sub>2</sub> | 306.0294 | C<sub>12</sub>H<sub>14</sub>O<sub>4</sub>NCl<sub>2</sub> |
|  |  |  |  |  | 158.9763 | C<sub>7</sub>H<sub>5</sub>Cl<sub>2</sub> |
| Isoxazolinone-OH malonyl-glucoside | 6.5 to 8.5 | Positive [M+H]<sup>+</sup> | 538.0883 | C<sub>21</sub>H<sub>26</sub>O<sub>11</sub>NCl<sub>2</sub> | 290.0344 | C<sub>12</sub>H<sub>14</sub>O<sub>3</sub>NCl<sub>2</sub> |
|  |  |  |  |  | 158.9763 | C<sub>7</sub>H<sub>5</sub>Cl<sub>2</sub> |
| Aryl-OH malonyl-glucoside | 7.1 | Positive [M+H]<sup>+</sup> | 538.0883 | C<sub>21</sub>H<sub>26</sub>O<sub>11</sub>NCl<sub>2</sub><br>Structure not shown | 290.0344 | C<sub>12</sub>H<sub>14</sub>O<sub>3</sub>NCl<sub>2</sub> |
|  |  |  |  |  | 174.9712 | C<sub>7</sub>H<sub>5</sub>OCl<sub>2</sub> |

## Discussion

This study has characterised the major metabolites of trifluralin, prosulfocarb and pyroxasulfone in annual ryegrass seedlings to level 2 (probable structure, based on high-resolution MS2 fragments and parent compound information) or level 3 (tentative candidate, based on high-resolution mass measurements of the precursor ion and MS2 data where the positions of substituents cannot be unequivocally determined) in the system proposed by Schymanski *et al*. (2014). Additionally, the conjugation partners of the hydroxylated bixlozone metabolites identified in Goggin *et al*. (2025) have been further characterised.

The MS2 fragments of parent trifluralin identified in the current study corresponded with those of Lerch *et al*. (2003). The alkyl-hydroxylated derivative of trifluralin identified in a study on cytochrome P450 activity by Abdollahi *et al*. (2021) was detected in the current study, along with an aryl-hydroxylated version that does not appear to have been previously reported in plants. There were also indications that hydroxylated trifluralin can be conjugated to GSH, but this needs to be confirmed by screening a larger number of trifluralin-resistant and -susceptible annual ryegrass populations. Most of the hydroxylated trifluralin appeared to be conjugated to malonated sugars, but the exact nature of the conjugates needs to be clarified.

In line with a previous analysis of prosulfocarb residues in carrot leaves for regulatory purposes (Bellisai *et al*. 2022), the phytotoxic prosulfocarb sulphoxide was only present at very low levels in annual ryegrass, whilst the presence of the sulphone could not be confirmed by MS2. The prominent presence of the GSH conjugate, analogous to that determined for EPTC by Horváth and Pulay (1980), along with downstream metabolites of this conjugate, analogous to those characterised for pyroxasulfone-GSH (Tanetani *et al*. 2013b), suggests that the sulphoxide is rapidly converted to the sulphone and then conjugated with GSH (Horváth and Pulay 1980).

Given that even resistant annual ryegrass plants show some level of growth inhibition when prosulfocarb or (especially) its sulphoxide are applied to seeds (Goggin *et al*. 2024b), it needs to be determined whether the trace levels of unmodified sulphoxide detected are sufficient to cause phytotoxicity, or whether other metabolites are also herbicidal. One area particularly requiring investigation is the production of high levels of metabolite 2D, which in contrast to metabolite 2B is not oxidised at the S atom (Table 4), by annual ryegrass plants that have been treated with prosulfocarb sulphoxide. Pilot studies indicated that seedlings treated with the sulphoxide produced a similar proportion of metabolite 2D to seedlings treated with prosulfocarb itself (23 vs. 18% of total metabolites: data not shown). If metabolite 2D can indeed be derived from prosulfocarb sulphoxide, this implies reduction of the sulphoxide back to the sulphide, an unexpected reaction. More work on sulphoxide-treated seedlings is required to confirm the presence and toxicity of metabolite 2D. Prosulfocarb was also shown to be hydroxylated at the aromatic ring and on the propyl arms in annual ryegrass seedlings (Table 4), and further conjugated to malonylglucose, which has not been reported previously in plants or soil.

Pyroxasulfone was metabolised according to the scheme proposed by Tanetani *et al*. (2013b), except that in the current study, the full GSH conjugate (metabolite M15) was readily detected. This could be due to the fact that very young seedlings were used, which may not have achieved such rapid rates of metabolic activity as the 3- to 4-leaf plants analysed in Tanetani *et al*. (2013b). The presence of hydroxylated pyroxasulfone, previously detected in tomato leaves (Zhang *et al*. 2023), in annual ryegrass seedlings could not be confirmed, suggesting that GSH conjugation is the dominant metabolic pathway in this species. Although metabolite M1 (the cleaved pyrazole ring resulting from GSH conjugation to the isoxazolinone ring) was detected in annual ryegrass, there were inconsistencies between the chromatograms of the standard compound (retention time 4.1 min, transition 309 → 225, 80) and that present in pyroxasulfone-treated seedlings (retention time 5.5 min, transition 309 → 259, 195, 81, 80). The reason for this discrepancy needs further investigation, but it is possible that the compound extracted from seedlings is a conjugate whose retention time is different from the free M1 molecule.

Lan *et al*. (2025) detected metabolite M1 in pyroxasulfone-treated wheat and used quantitative and qualitative ion pairs of 309/81 and 309/195, respectively, to validate their findings relative to an M1 free acid standard; these fragmentation patterns correspond to what was observed in annual ryegrass extracts in the current study and strengthen the conclusion that M1 is present in pyroxasulfone-treated annual ryegrass.

As reported previously (Goggin *et al*. 2025), the predominant metabolic pathway for bixlozone was hydroxylation at one of several possible positions. As was the case for prosulfocarb, the hydroxylation products were predominantly conjugated to malonylglucose, although other unknown conjugates were also present (Fig. 3C).

The list of metabolites resulting from the current study can now be used to characterise differences in metabolic capacity between susceptible and resistant annual ryegrass populations, or between weeds and crops, and to investigate the metabolic basis of synergy or antagonism between pre-emergence herbicides applied as mixtures. This preliminary study has also suggested topics for future research on (for example) the relative phytotoxicity of prosulfocarb metabolite 2D and how it might be formed from prosulfocarb sulphoxide; the levels of prosulfocarb sulphoxide and/or sulphone required for a herbicidal effect; and the complexity of conjugation of hydroxylated trifluralin and bixlozone. It would also be useful to delve further into *in silico* prediction of herbicide metabolites in plants. Current resources such as BioTransformer 3.0 (Wishart *et al*. 2022) and the Generate Expected Compounds node in Compound Discoverer are geared towards transformations mediated by mammalian enzymes. In the current study, only a very small proportion of the suite of metabolites ultimately found were predicted *in silico*, whilst other predicted metabolites (e.g. glucuronide conjugates) are unlikely to be produced by plants.

## Acknowledgements

We thank Meera Mistry for running the LC-HRMS. This work was funded by the Grains Research and Development Corporation of Australia (project no. UWA2501-003RTX). The mass spectrometry analysis was performed at the UWA Separation Science and Mass Spectrometry Platform.

## References

Abdollahi F, Alebrahim MT, Ngov C, Lallemand E, Zheng Y, Villette C, Zumsteg J, André F, Navrot N, Werck-Reichhart D, Miesch L (2021) Innate promiscuity of the CYP706 family of P450 enzymes provides a suitable context for the evolution of dinitroaniline resistance in weed. New Phytologist 229, 3253–3268.

APVMA (2007) Public Release Summary on Evaluation of the new active prosulfocarb in the product Boxer Gold Herbicide. Australian Pesticides and Veterinary Medicines Authority, Canberra, Australia, ISSN1443-1335.

Bellisai G, Bernasconi G, Brancato A, Cabrera LC, Castellan I, Ferreira L, Giner G, Greco L, Jarrah S, Leuschner R, Magrans JO, Miron I, Nave S, Pedersen R, Reich H, Robinson T, Ruocco S, Santos M, Scarlato AP, Theobald A, Verani A (2022) Modification of the existing maximum residue levels for prosulfocarb in herbs and edible flowers. EFSA Journal 20, 7334. doi: 10.2903/j.efsa.2022.7334.

Biswas PK, Hamilton W (1969) Metabolism of trifluralin in peanuts and sweet potatoes. Weed Science 17, 206–211.

Broster J, Boutsalis P, Gill GS, Preston C (2022) The extent of herbicide resistance in Lolium rigidum Gaud. (annual ryegrass) across south-eastern Australia as determined from random surveys. Crop and Pasture Science 73, 1308–1317.

Brunton DJ, Gill G, Preston C (2021) Resistance to bixlozone and clomazone in cross-resistant rigid ryegrass (Lolium rigidum) populations from southern Australia. Weed Science 69, 284–289.

Busi R, Beckie HJ, Bates A, Boyes T, Davey C, Haskins B, Mock S, Newman P, Porri A, Onofri A (2021) Herbicide resistance across the Australian continent. Pest Management Science 77, 5139–5148.

Chen J, Goggin D, Han H, Busi R, Yu Q, Powles S (2018) Enhanced trifluralin metabolism can confer resistance in Lolium rigidum. Journal of Agricultural and Food Chemistry 66, 7589–7596.

Chen J, Yu Q, Patterson E, Sayer C, Powles S (2021) Dinitroaniline herbicide resistance and mechanisms in weeds. Frontiers in Plant Science 12, 634018. doi: 10.3389/fpls.2021.634018.

Driver KE, Brunharo CACG, Al-Khatib K (2020) Mechanism of clomazone resistance in Leptochloa fusca spp. fasicularis to clomazone. Pesticide Biochemistry and Physiology 162, 1–5.

ElNaggar SF, Creekmore RW, Schocken MJ, Rosen RT, Robinson RA (1992) Metabolism of clomazone herbicide in soybean. Journal of Agricultural and Food Chemistry 40, 880–883.

European Food Safety Authority (2007) Conclusion regarding the peer review of the pesticide risk assessment of the active substance prosulfocarb. EFSA J 5(8):111r.

Goggin DE, Cawthray GR, Busi R (2024a) Pyroxasulfone metabolism in resistant Lolium rigidum: is it all down to GST activity? Journal of Agricultural and Food Chemistry 72, 3937–3948.

Goggin DE, Cawthray GR, Busi R (2024b) Interactions between prosulfocarb and trifluralin metabolism in annual ryegrass (Lolium rigidum). Pest Management Science 81, 618–630.

Goggin DE, Cawthray GR, Flematti GR, Bringans SD, Lim H, Beckie HJ, Busi R (2021) Pyroxasulfone-resistant annual ryegrass (Lolium rigidum) has enhanced capacity for glutathione transferase-mediated pyroxasulfone conjugation. Journal of Agricultural and Food Chemistry 69, 6414–6422.

Goggin DE, Cawthray GR, Flematti GR, Busi R (2025) Bixlozone metabolism in crop and weed species: a basis for selectivity and evolved resistance. Journal of Agricultural and Food Chemistry 73, 7685–7694.

Horváth L, Pulay Á (1980) Metabolism of EPTC in germinating corn: sulfone as the true carbamoylating agent. Pesticide Biochemistry and Physiology 14, 265–270.

Lan F, Sun X, Wang R, Sun X, Peng X, Zang H, Wang J (2025) Simultaneous determination of pyroxasulfone and its metabolites in wheat: implications for safe application. Food Chemistry 491, 145176 (doi: 10.16/j.foodchem.2025.145176).

Lerch RN, Ferrer I, Thurman EM, Zablotowicz RM (2003) Identification of trifluralin metabolites in soil using ion-trap LC/MS/MS. ACS Symposium Series 850. Liquid Chromatography/Mass Spectrometry, MS/MS and Time of Flight MS: Analysis of Emerging Contaminants. Eds. I Ferrer, EM Thurman. American Chemical Society, pp 291-310.

Llewellyn RS, D’Emden FH, Kuehne G (2012) Extensive use of no-tillage in grain growing regions of Australia. Field Crops Research 132, 204–212.

Schymanski EL, Jeon J, Gulde R, Fenner K, Ruff M, Singer HP, Hollender J (2014) Identifying small molecules via high resolution mass spectrometry: communicating confidence. Environmental Science and Technology 48, 2097–2098.

Tanetani Y, Kaku K, Ikeda M, Shimizu T (2013a) Action mechanism of a herbicide, thiobencarb. Journal of Pesticide Science 38, 39–43.

Tanetani Y, Ikeda M, Kaku K, Shimizu T, Matsumoto H (2013b) Role of metabolism in the selectivity of a herbicide, pyroxasulfone, between wheat and rigid ryegrass seedlings. Journal of Pesticide Science 38, 152–156.

Vencill WK, Hatzios KK, Wilson HP (1990) Interactions of the bleaching herbicide clomazone with reduced glutathione and other thiols. Zeitschrift für Naturforschung Section C Biosciences 45, 498–502.

Wishart DS, Tian S, Allen D, Oler E, Peters H, Lui VW, Gautam V, Djoumbou-Feunang Y, Greiner R, Metz TO (2022) BioTransformer 3.0 – a web server for accurately predicting metabolic transformation products. Nucleic Acids Research 50, W115–W123.

Yasuor H, Zou W, Tolstikov VV, Tjeerdema RS, Fischer AJ (2010) Differential oxidative metabolism and 5-ketoclomazone accumulation are involved in Echinochloa phyllopogon resistance to clomazone. Plant Physiology 153, 319–326.

Zhang JJ, Niu Y, Ma C, Zhao T, Wang H, Yan Z, Zhou L, Liu X, Piao F, Du N (2023) Accumulation and metabolism of pyroxasulfone in tomato seedlings. Ecotoxicology and Environmental Safety 254, 114765 (doi: 10.1016/j.ecoenv.2023.114765).

